# Forgetting without erasure? Theory and tests for permanent, gated memory in single cells

**DOI:** 10.64898/2026.11.29.770064

**Authors:** Sudhakaran Prabakaran

## Abstract

Single cells habituate, recover and retain savings, yet it is unknown whether recovery erases cellular memory or merely hides it. We formalize two architectures: decaying memory, in which every memory variable relaxes at rest, and a permanent store expressed through a stimulus-keyed gate. We prove that decaying models lose every memory effect at long delays, with savings decaying at the slowest rest rate, confirmed to within 1% in published models. Both architectures fit published *Stentor coeruleus* habituation data, a decaying model slightly better. In 257 recorded *Stentor roeselii* cells, the probability of detaching did not rise with successive contractions, as a stochastic gate predicts, and later stimuli more often evoked contraction directly, a history effect the gate reproduces only weakly. The architectures make opposite predictions for long-delay savings, cue-induced reinstatement and inheritance across divisions, which existing data do not test.

## 1. Introduction

Learning in single cells has been studied for more than a century, and its interpretation has often been contested[1–3]. Habituation, the progressive decline of a response to a repeated, inconsequential stimulus, is now well documented in ciliates and slime moulds[4–6] and is increasingly treated as a problem of molecular computation rather than neural circuitry[7–10]. The ciliate *Stentor coeruleus* is the best-characterized case. Individual cells habituate to mechanical taps through a single, step-like switch in contraction probability, and the graded population curve arises from variation in switching times among cells[5]. Recovery requires new protein synthesis, habituation involves calcium signalling and protein phosphorylation, and the memory is maintained in the progeny of cells that divide during training[11]. A receptor-inactivation model accounts for much of this behaviour[12]. In *Stentor roeselii*, repeated irritation elicits Jennings’s hierarchy of avoidance behaviours, from bending and ciliary alteration through contraction to detachment[1]: pulsed stimulation showed that individual cells skip or reorder early steps rather than following a deterministic ladder and decide memorylessly—like a coin toss—whether to contract again or detach[13], whereas continuous exposure quantified state durations across 188 cells and revealed a subset that detach without prior contraction[14]. Other ciliates produce elaborate behaviour that has been explained mechanistically without any learned component: hunting in *Lacrymaria olor* emerges from coupled ciliary and contractile active systems[15], and its neck extension from curved-crease origami of the cytoskeleton[16]. Whether such behaviour also depends on a cell’s history has not been tested.

Biochemical models of single-cell habituation, including receptor-inactivation models in which depleted receptors are resynthesized at rest[12], networks built on negative-feedback and incoherent-feedforward motifs that reproduce every single-stimulus hallmark[17–19], multiple-timescale models[20], and fading-memory formulations[21], share one property: the variables that carry the memory relax to baseline when stimulation stops. In these models, forgetting is erasure.

A different possibility has long been discussed for animal memory. Information can be available (stored) without being accessible (retrievable)[22], and retrieval depends on the match between cue and encoding[23]. Extinguished responses return with time, context change or reinforcer exposure[24]. In rodents, memories made inaccessible by protein synthesis inhibition can still be retrieved by direct activation of the cells that encoded them[25–28]. Memory systems in general may separate the representations used for storage from those used for retrieval[29].

Here we ask whether single-cell data can distinguish erasure from loss of access, and whether a single dynamical gate can mechanistically unify our earlier pulsed[13] and continuous-exposure[14] *S. roeselii* studies alongside *S. coeruleus* habituation[5,11,12]. We formalize a minimal store-and-gate architecture, prove what decaying models can and cannot do, confront both architectures with these published *Stentor* datasets, and identify the measurements on which they disagree.

## 2. Results

### 2.1. A permanent store read through a stimulus-keyed gate

In the access model (figure 1), each stimulus is a pulse with a band *b*, representing an independent sensory channel—such as mechanical versus photic or electrical stimulation, which habituate without cross-transfer in *S. coeruleus*[4], or distinct mechanoreceptor subpopulations—and an intensity *u* ∈ [0, 1]. The store *S_b_* is written only by suprathreshold stimuli and never decays; the gate *G_b_* is opened by any stimulus in band *b*, including a weak stimulus that writes nothing, and closes at rest. Behaviour depends on their product, *E_b_* = *αG_b_S_b_*, through a sigmoidal read-out (Methods). The record therefore persists indefinitely but affects behaviour only while the matching gate is open.

**Figure 1.**
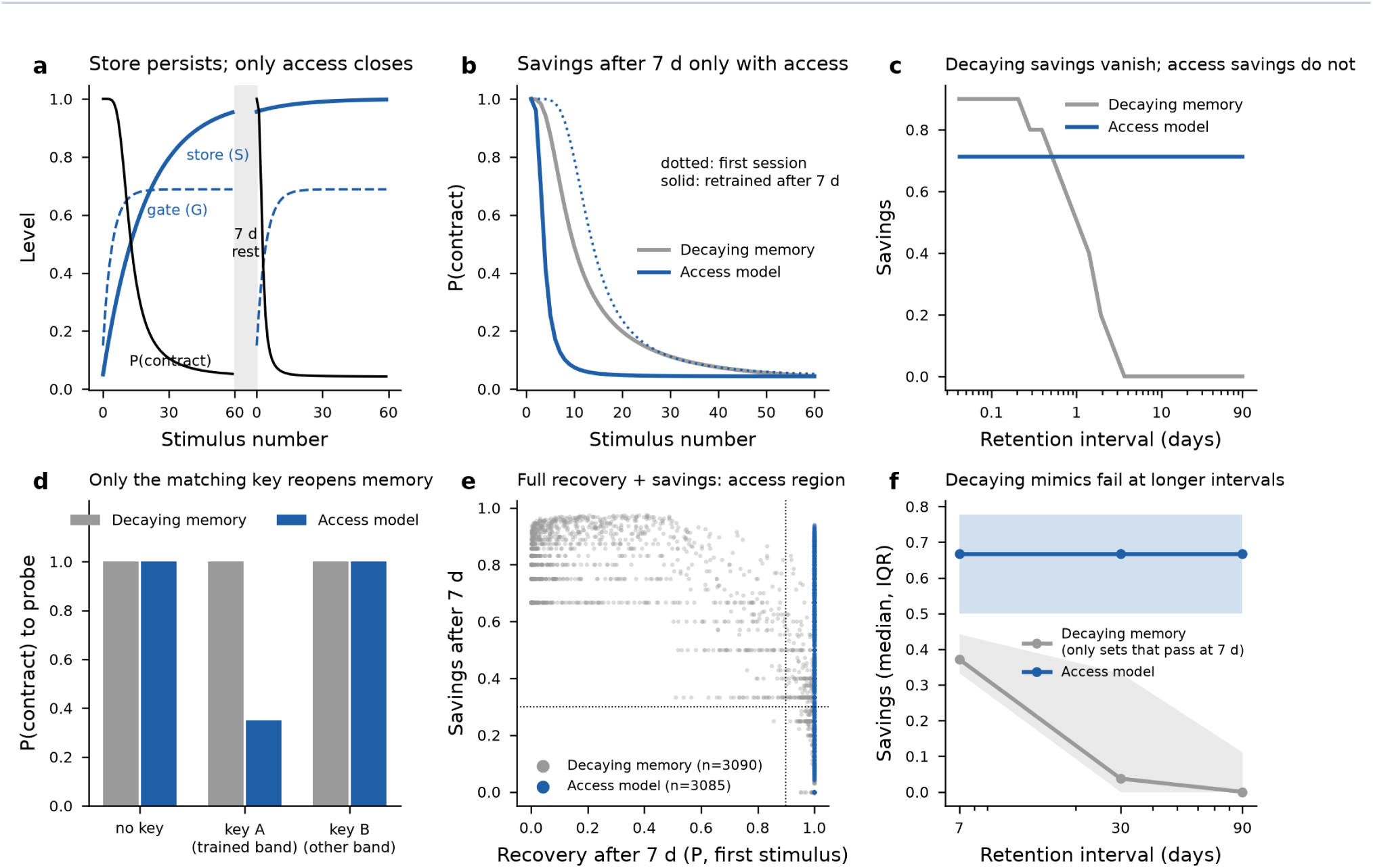
A permanent store read through a stimulus-keyed gate (illustrative parameters) (a) Store (*S*), gate (*G*) and probability of contraction during training, a 7-day rest and retraining in the access model. (b) Habituation curves in the first session (dotted) and on retraining after 7 days (solid) for the access model and a two-timescale decaying model. (c) Savings against retention interval. (d) Response to a probe 7 days after training, with no key, a weak key in the trained band A or a weak key in another band B. (e) Recovery against savings after 7 days for 6,000 sampled parameter sets per model; dotted lines mark the thresholds used in the text. (f) Savings at 7, 30 and 90 days for the decaying-model sets that pass at 7 days, compared with the access model (median and interquartile range). Parameters are illustrative; the single 12-min gate is not supported by the fits in figure 3.

With illustrative parameters (a single gate time constant of 12 min; see below for fitted values), the access model recovered fully after rest yet re-habituated faster at every interval tested, needing 14 stimuli to reach criterion on first training and 4 on retraining from 1 h to 30 days (figures 1a–c). A two-timescale decaying model needed 10 stimuli initially, and 1, 2, 5, 9 and 10 stimuli after 1 h, 6 h, 1 day, 3 days and 7 days. Three weak pulses in the trained band, given 7 days after training and below the write threshold, reduced the response to the next probe from 1.00 to 0.35; pulses in another band had no effect (figure 1d). Across 6,000 random parameter sets per model, full recovery with savings above 0.3 at 7 days occurred in 86.3% of habituating access-model sets (2,663 of 3,085) and 6.9% of decaying sets (214 of 3,090) (figure 1e). The decaying sets that succeeded still lost their savings, from a median of 0.372 at 7 days to 0.037 at 30 days and 0.000 at 90 days, whereas the access model held 0.667 throughout (figure 1f). Because permanent savings are built into the access model, these simulations illustrate the architecture; they do not test it.

### 2.2. Decaying memory loses every effect at the slowest rest rate

To compare the architectures without relying on particular parameters, we defined a model to have decaying memory if every trajectory at rest converges to a set of states on which every test (a single probe, a retraining series, or a weak key followed by a probe) gives its naive value. Theorem 1 states that in such a model every memory effect returns to its naive value as the rest lengthens (electronic supplementary material, Document S1). It follows from the definition and continuity alone, and its role is to make the comparison one between classes of model.

The more informative result concerns rates. If the slowest transverse relaxation rate at rest, *μ*_1_, is simple and real, any effect whose read-out is sensitive to the slowest mode decays exactly as *e*^−*μ*₁*τ*^, and no effect decays more slowly (Theorem 2a,b). When the read-out is flat at the naive state, as for any Hill function of order ℎ > 1, the probe deficit decays faster, at ℎ*μ*_1_, while savings still decay at *μ*_1_ (Theorem 2c). In a two-timescale decaying model with ℎ = 4, the probe deficit decayed at 4.0000 *μ*_1_ and savings at 1.0010 *μ*_1_, a ratio of 3.9960; with ℎ = 2 and ℎ = 1 the ratios were 1.9990 and 0.9995 (figure 2f). In the same model, a probe 1 day after training was within 0.0421 of its naive value while savings were still 0.5; savings fell to 0.2 at 2 days, 0.1 at 3 days and 0 at 5 days. Savings after near-complete recovery are therefore generic in decaying models with sigmoidal read-outs, and explain the 6.9% of decaying sets in figure 1e.

**Figure 2.**
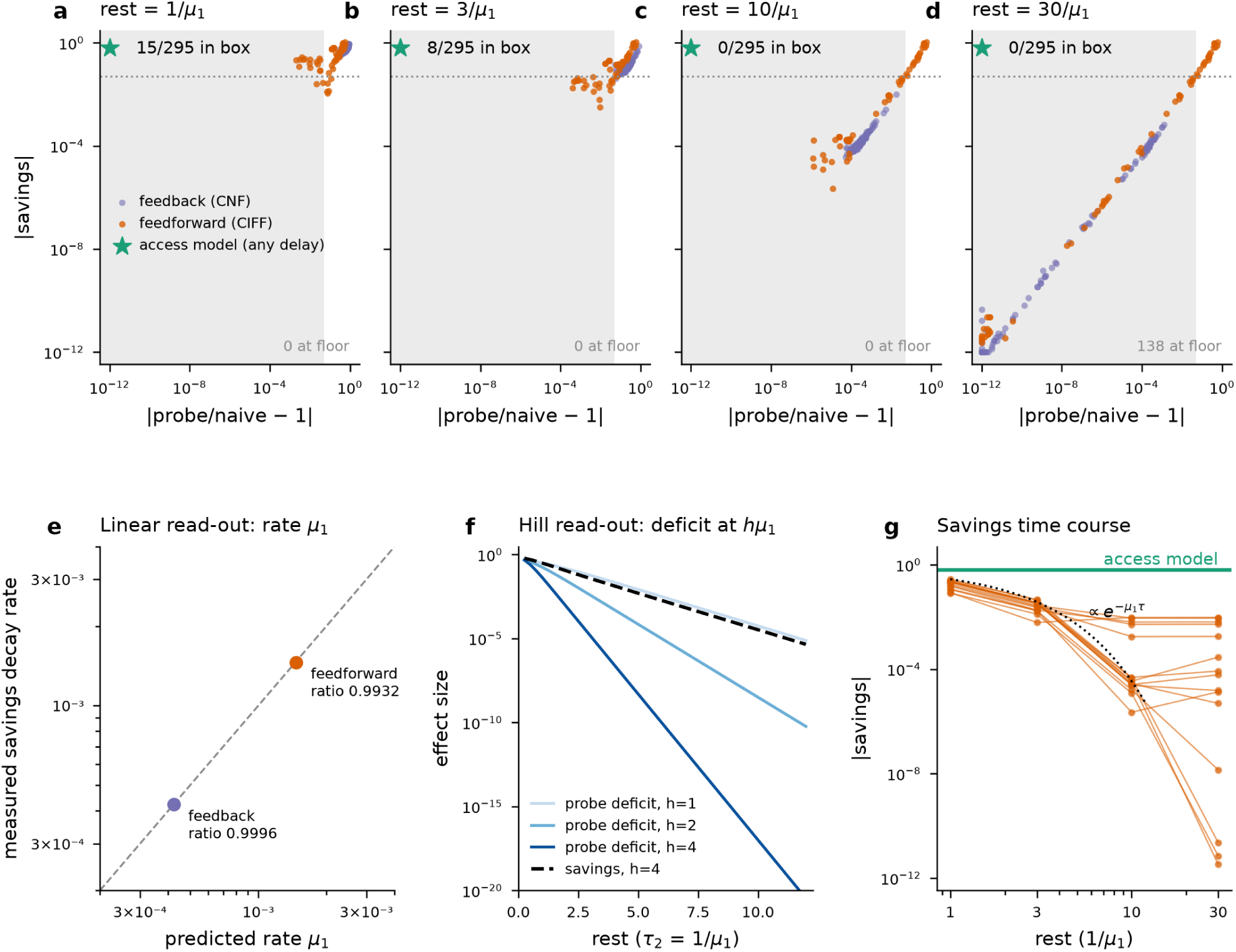
Decaying memory loses its savings at the slowest rest rate. (a–d) Magnitude of savings against deviation of the probe from its naive value for 295 habituating parameter sets of the published feedforward (orange) and feedback (purple) models of Eckert et al., after rests of 1/µ_1_ (a), 3/µ_1_ (b), 10/µ_1_ (c) and 30/µ_1_ (d). The shaded band marks a probe within 5% of naive and the dotted line savings of 0.05; counts give sets inside both. Values below 10^−12^ are drawn at 10^−12^ (138 sets at 30/µ_1_). The star marks the single-store access model. (e) Measured decay rate of savings against the predicted slowest rest rate µ_1_ for the published models. (f) In a two-timescale decaying model with a Hill read-out, the probe deficit decays at *h*µ_1_ (h = 1, 2, 4) while savings decay at µ_1_. (g) Savings against rest for the 15 sets that show savings after near-complete recovery at 1/µ_1_, compared with *e*^−µ1τ^ (dotted) and the access model. Curves that level off belong to sets with a permanent, ungated residue that the probe also detects. Savings in (a–d) and (g) are summed-response savings over the first 10 retraining stimuli; in (f) they are the mean per-stimulus reduction in contraction probability.

In the published incoherent-feedforward and negative-feedback models of Eckert et al.[17], whose read-outs are not flat, the measured decay rates of savings matched *μ*_1_ to within 1% (ratios 0.9932 and 0.9996; figure 2e). Across 295 habituating parameter sets drawn from their validated ranges, 15 combined a probe within 5% of naive with savings above 0.05 after a rest of 1 / *μ*_1_ (maximum 0.281; 9 with a 2% criterion), and 8 did so after 3 / *μ*_1_ (maximum 0.202; 2 with a 2% criterion) (figures 2a–d). These savings then decayed as predicted: by a median factor of 0.151 between 1 / *μ*_1_ and 3 / *μ*_1_ (*e*^−2^ = 0.135) and 0.00114 between 3 / *μ*_1_ and 10 / *μ*_1_ (*e*^−7^ = 0.00091) (figure 2g). No set qualified at 10 / *μ*_1_ or 30 / *μ*_1_, as Theorem 1 guarantees. Thirty-one jointly sampled sets retained a permanent residue along a direction with zero rest eigenvalue; because this residue was not gated, it appeared as facilitation with incomplete recovery (correlation between lasting savings and probe deviation 0.971), never as savings after complete recovery. In 86.5% of the habituating jointly sampled feedforward sets the response overshot during rest and crossed the conventional 95% recovery threshold at a median of 0.12 / *μ*_1_, so delays expressed in recovery times can make transient savings look persistent.

Savings after near-complete recovery at any single delay therefore cannot distinguish the architectures. What distinguishes them is how savings change with delay: a slope of −*μ*_1_ in log savings for decaying memory and zero for a store. Proposition 3 makes the corresponding requirement explicit: complete recovery with savings that do not decay requires a non-decaying state that a single probe cannot detect and that stimulation within the test makes readable (electronic supplementary material, Document S1). The product *E* = *αGS* is the simplest way to meet it, not the only one.

### 2.3. Both architectures reproduce step-like switching and published timescales

To confront the architectures with data, we built stochastic single-cell versions in which each cell switches in continuous time between a responsive and a habituated state, as in the two-state description of *Stentor*[5], with switching hazards driven by the expressed memory and dependent on stimulus force and interval (Methods). Raw single-cell records are not deposited, so we extracted every quantitative behavioural result stated in the text of the relevant papers[5,11,12] (42 entries; Table S1) and fitted 14 of them: habituation and recovery half-lives and plateaus, the fraction responsive after a 15-min pause, the reverse transition rate during training, the dependence of switching on force and interval, the step-time distributions at two forces, and a savings result after a 6-h rest. Three variants were compared at matched complexity: a decaying-memory model (12 parameters), an access model with a two-timescale gate (12 parameters), and an access model with a single gate (11 parameters).

All variants produced one step per cell and a graded population curve (figures 3a,b). The decaying model fitted best (*χ*^2^ = 7.08; AIC 31.1, BIC 38.7), followed by the two-timescale access model (*χ*^2^ = 13.71; AIC 37.7, BIC 45.4; ΔAIC = ΔBIC = Δχ² = 6.63 at equal parameter count k = 12) and the single-gate access model (*χ*^2^ = 32.83; AIC 54.8, BIC 61.9) (figure 3f). Both 12-parameter models reproduced the habituation half-life (6.03 and 6.14 min against 6.047 min reported), the recovery half-life (6.12 and 5.86 min against 6.029 min), the reverse transition rate during training (0.0012 and 0.0010 min^−1^ against about 0.001), the 3- to 6-fold slowing at high force (4.59 and 4.48), and an Erlang-like step-time distribution at that force (CV 0.49 and 0.45 against 0.45) (figures 3b–e). The single-gate access model failed because one time constant cannot simultaneously hold cells habituated between stimuli, recover within minutes once stimuli stop, and switch with geometric variability and force sensitivity (holding cells habituated collapsed its step-time CV to 0.16 against 0.95 and its force ratio to 1.05 against 2.0). Either architecture therefore needs two timescales in the expressed variable, and the 12-min gate of figure 1 is not supported: the fitted gate time constants were 0.63 and 28 min.

**Figure 3.**
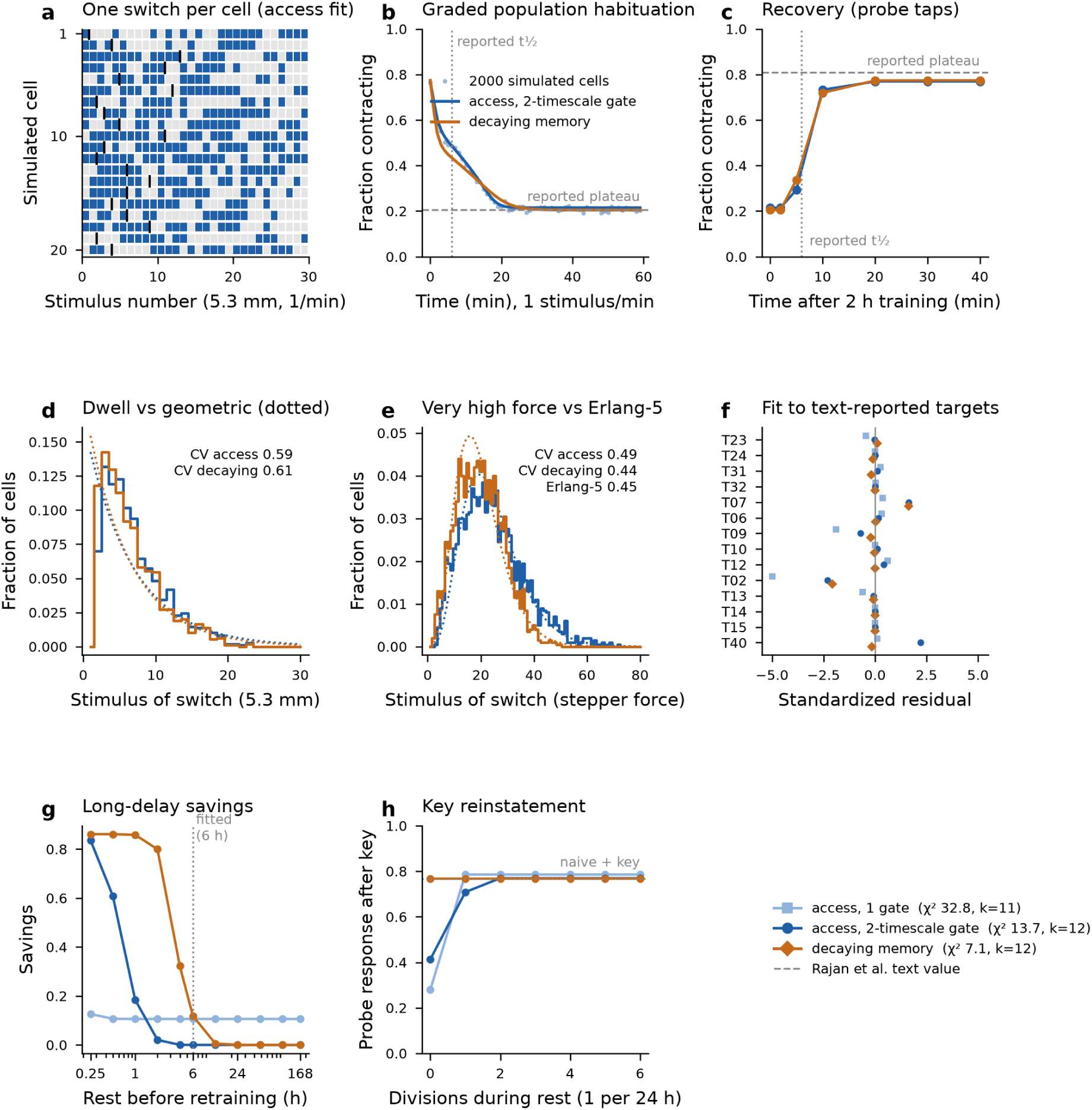
Stochastic single-cell models fitted to published *Stentor* results. (a) Contraction records of 20 simulated cells (fitted two-timescale access model; 5.3-mm stimuli at 1 per min); black ticks mark each cell’s single switch. (b) Population habituation (2,000 simulated cells) for the fitted two-timescale access and decaying models, with reported half-life and plateau. (c) Recovery measured by probe stimuli after 2 h of training. (d,e) Distributions of the stimulus at which cells switch at 5.3 mm (d), compared with geometric distributions of the same mean (dotted), and at high force (e), compared with an Erlang distribution with shape 5. Coefficients of variation printed in (d) and (e) are computed from the plotted simulated samples; the fitted values reported in the text and Table S2 differ slightly (0.58 and 0.61 in (d); 0.49 and 0.45 in (e)). (f) Standardized residuals for each fitted target and model (Table S2). (g) Savings against rest before retraining, with the fitted 6-h target marked. (h) Probe response after a weak key given 24 h after full recovery, against the number of divisions during the rest (one per 24 h); the dashed line marks naive cells given the same key. Single-gate access model: χ² = 32.8, k = 11; two-timescale access model: χ² = 13.7, k = 12; decaying model: χ² = 7.1, k = 12.

Most of the two-timescale access model’s excess misfit came from two targets. Matching rapid switching forced its unit-bounded store to saturate within about two stimuli (S ≈ 1), leaving no headroom for faster re-acquisition once the gates closed and hence predicting no savings after 6 h (ratio 1.00 against 0.889), and its step times were less variable at the lower force than the reported geometric distribution (CV 0.58 against 0.93; decaying model 0.61 against 0.92). Two features withheld from fitting were under-predicted by both architectures: a step-detection procedure applied to simulated records found a significant step in 32% (access) and 31% (decaying) of cells, against 20 of 22 cells reported[5], and the regression of progeny on parent contraction frequency had slopes of 0.68 and 0.70, against 0.96 reported[11]. These comparisons are limited: the targets are summary statistics without reported uncertainties, which we assigned; 11 point targets and 3 one-sided targets constrain 11 to 12 parameters; several parameters sit at their bounds; and the savings target is a 1970 result of Wood[30], as cited in[12]. On current evidence, a decaying model with a slow variable of about 2.1 h describes the published data slightly better, and neither architecture captures how sharply steps appear in real cells.

### 2.4. Where the architectures diverge

With the fitted parameters, the architectures disagree in three regimes that have not been measured in *Stentor* (figures 3g,h). First, savings in the decaying model fell from 0.86 at 1 h to 0.12 at 6 h and 0 from 24 h; the single-gate access model retained a permanent saving of 0.106 from 2 h to 7 days with complete recovery of the first response, whereas the two-timescale access model lost its savings by 4 h (0.000) only because its unit-bounded store had already saturated on first training (replacing that unit bound with an unsaturated pooled store preserves long-delay savings; figure 4a). Second, even with a saturated unit store, ten weak key stimuli given 24 h after full recovery reopened the gate onto S ≈ 1 and reduced the next probe response to 0.41 (two-timescale access) and 0.28 (single-gate access), against 0.77 and 0.79 in naive cells (S = 0) given the same key; the decaying model was indistinguishable from naive (0.77). The access-model effect was unchanged at 7 days. Third, savings in the single-gate access model fell stepwise with the number of divisions (0.106, 0.043, 0.022, 0.014 and 0.007 after 0–4 divisions) regardless of their timing, whereas savings in the decaying model depended on time only.

**Figure 4.**
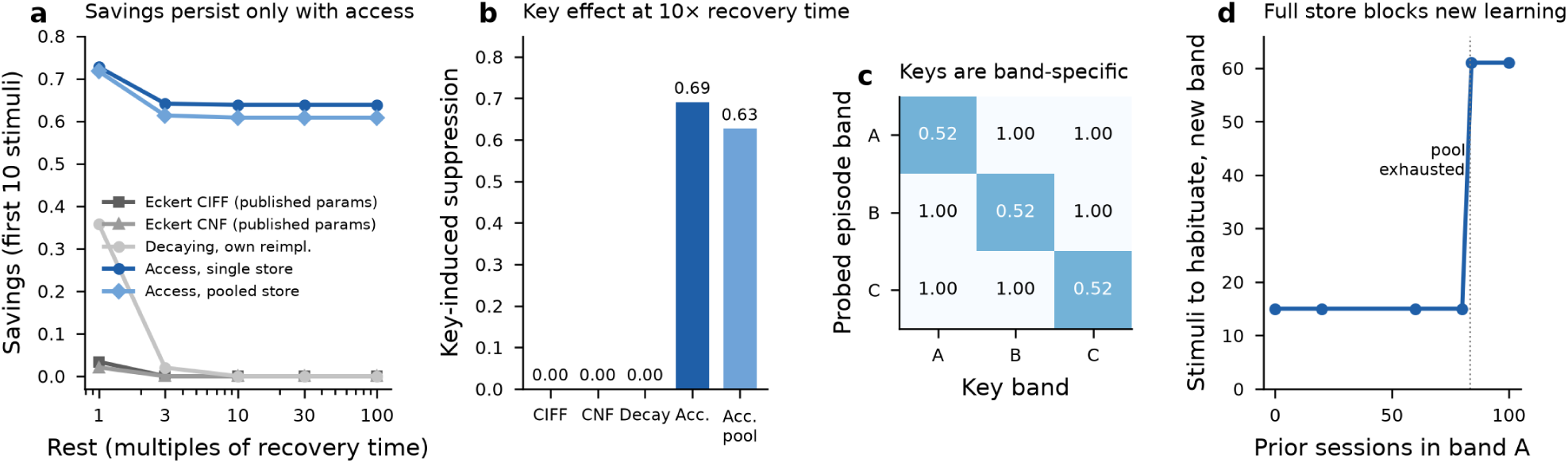
Published decaying models and access models under a common protocol, and capacity of a pooled store. (a) Savings against rest in multiples of each model’s recovery time for the published Eckert et al. models, a reimplemented decaying model, and the single-store and pooled access models. (b) Key-induced suppression at 10 recovery times. (c) Response to a probe in each band after a weak key in each band, 7 days after three episodes written in bands A, B and C. (d) Stimuli needed to habituate to a new band against prior training sessions in band A; the dotted line marks exhaustion of the pool.

The same contrasts appear when the access model is compared with the published models of Eckert et al. under a common protocol (figure 4). After one recovery time, savings were 0.034 (feedforward) and 0.021 (feedback), and zero after three or more; a weak key had no detectable effect. The single-store and pooled access models retained savings of 0.638–0.641 and 0.608–0.613 and showed key-induced suppression of 0.691 and 0.627 (figures 4a,b). Reinstatement was specific to the band in which the record was written: in a pooled store holding episodes in three bands, each key reduced the response in its own band to 0.52 and left the other two at 1.00 (figure 4c).

A pooled store, in which each training episode irreversibly converts part of a finite pool of unwritten molecules into its own layer, makes a further prediction. Weekly sessions each added a layer; the first was intact after 110 sessions, and the pool was exhausted at session 84, matching the analytic capacity of 83.3 sessions. Exhaustion erased nothing but blocked new learning: a new band that habituated in 15 stimuli in a fresh cell did not habituate within 60 stimuli once the pool was empty (figure 4d). In an append-only store, the limit of capacity therefore appears as a failure to learn rather than as forgetting.

### 2.5. The *S. roeselii* hierarchy as a gate whose speed is set by a store

Whereas repeated benign taps in *S. coeruleus* suppress contraction, noxious particulate irritation in *S. roeselii* drives progressive defensive escalation[13]. We next asked whether the same separation of a persistent store from a reversible dynamical gate can generate this avoidance hierarchy when the store facilitates rather than inhibits gate progression. Here the gate is the number of phosphorylated sites on a 12-site protein, raised during irritation and lowered by a phosphatase; behaviour is set by the deepest layer reached, from bending to detachment. A permanent store, written by time spent at contraction depth during previous exposures, acts only by raising the kinase rate (Methods). Experienced cells were produced by simulated prior exposure followed by rest, not by assigning a starting state.

Stochastic access produced both reversals and skipped steps, but they had different origins (figure 5; Table 1). Reversals arose from phosphatase back-steps and occurred whether or not behaviour was scored with a 2-s minimum dwell approximating video resolution. In distributive phosphorylation, where each event adds one site, every layer is visited, and skips appeared only under the scoring filter (unfiltered fraction 0.000 in naive and experienced cells). Genuine skips required processive phosphorylation (unfiltered 0.208 naive and 0.215 experienced). Experience, acting through the store, halved the median time to detachment in distributive cells (83.8 to 41.1 s) and reduced reversals (0.323 to 0.115), and increased scored skips (0.015 to 0.093) largely through faster traversal combined with finite scoring resolution. A deterministic threshold ladder of the kind proposed by Staddon[31], simulated with the same thresholds and with cell-to-cell variation, never produced reversals and produced at most 0.021 scored skips (figure 5c). Order reversals therefore distinguish stochastic access from a deterministic ladder. The shape parameter of the distribution of detachment times bounds the number of rate-limiting steps from above[32] but was far below the 11 steps required (2.44–5.45; figure 5d), so it cannot be used to count sites. Its comparison with recorded behaviour is described next.

**Figure 5.**
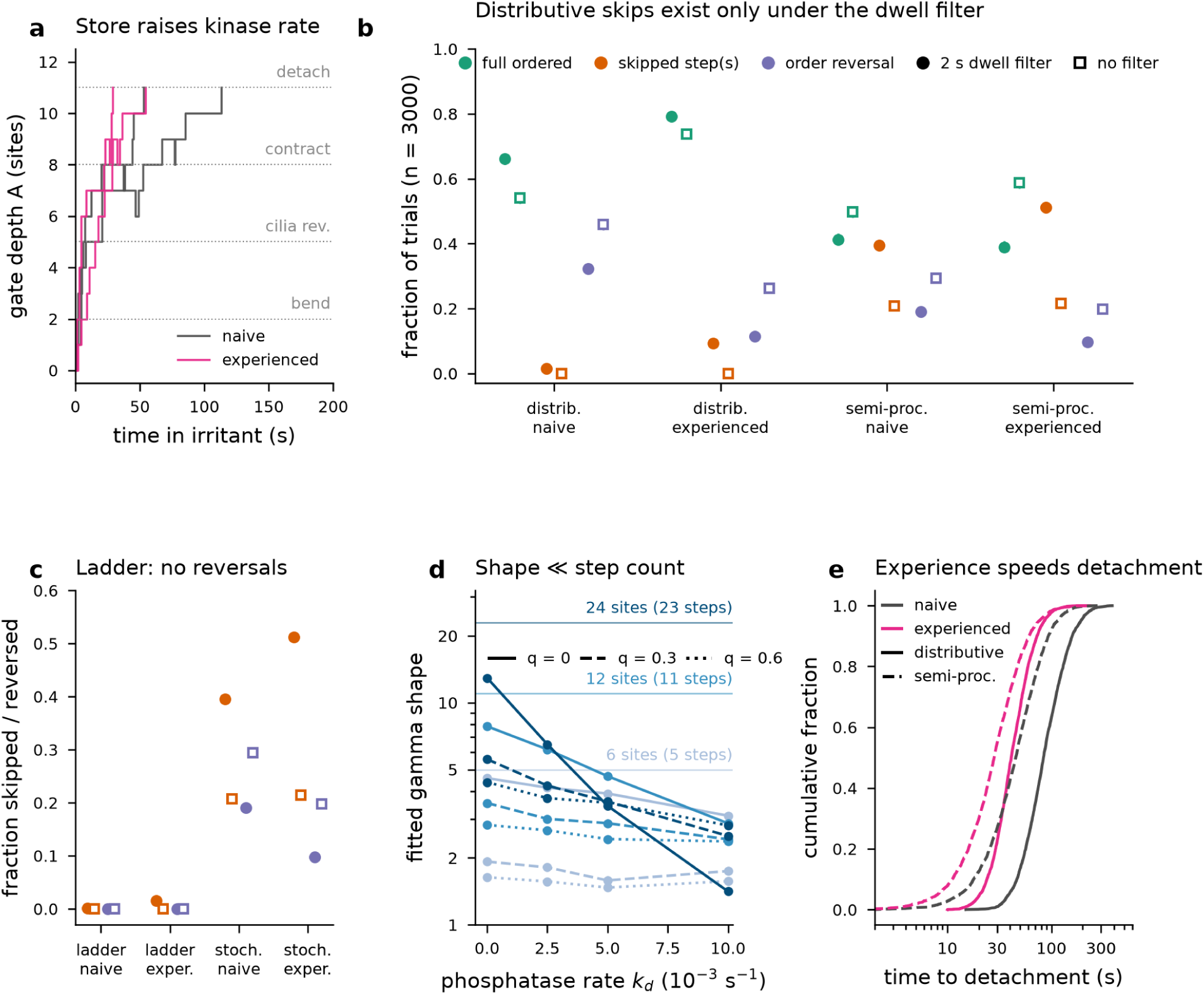
The *S. roeselii* hierarchy as a gate whose speed is set by a permanent store. (a) Gate trajectories for naive and experienced cells, with behavioural thresholds. (b) Fractions of full ordered, skipped and reversed sequences scored with a 2-s minimum dwell (filled circles) or without a filter (open squares) for distributive or semi-processive phosphorylation in naive or experienced cells (n = 3,000 trials each; 95% Wilson intervals, mostly smaller than the markers). (c) Skipped and reversed fractions for a deterministic threshold ladder compared with the stochastic gate. (d) Maximum-likelihood gamma shape of detachment times against phosphatase rate for 6, 12 and 24 sites and processivity 0, 0.3 and 0.6; horizontal lines mark the number of steps to detachment, which bounds the shape from above. (e) Cumulative distributions of time to detachment.

**Table 1.** Behavioural sequences from the store-and-gate hierarchy model (n = 3,000 simulated trials per condition; 95% Wilson intervals). Fractions varied by at most 0.030 across five random-number streams.

| **Condition** | **Full ordered (2-s filter)** | **Skipped (2-s filter)** | **Skipped (no filter)** | **Reversal (2-s filter)** | **Reversal (no filter)** | **Median time to detachment (s)** |
|---|---|---|---|---|---|---|
| Distributive, naive | 0.661 [0.644, 0.678] | 0.015 [0.012, 0.020] | 0.000 [0.000, 0.001] | 0.323 [0.307, 0.340] | 0.458 [0.441, 0.476] | 83.8 |
| Distributive, experienced | 0.792 [0.777, 0.806] | 0.093 [0.083, 0.104] | 0.000 [0.000, 0.001] | 0.115 [0.104, 0.127] | 0.262 [0.247, 0.278] | 41.1 |
| Semi-processive, naive | 0.413 [0.396, 0.431] | 0.396 [0.378, 0.413] | 0.208 [0.194, 0.223] | 0.191 [0.177, 0.205] | 0.295 [0.279, 0.311] | 45.4 |
| Semi-processive, experienced | 0.390 [0.373, 0.408] | 0.512 [0.494, 0.530] | 0.215 [0.201, 0.230] | 0.098 [0.088, 0.109] | 0.197 [0.183, 0.212] | 28.2 |

### 2.6. Testing the hierarchy model against recorded *S. roeselii* behaviour

We next compared the gate model with two published datasets from *S. roeselii*: 69 cells in 56 videos stimulated by pulses of beads[13], in which every behaviour was time-stamped relative to each pulse, and 188 cells under continuous exposure to carmine beads[14], for which the sequence of behaviours, the time spent in each and the number of contractions were recorded (Methods).

In neither dataset did the probability of leaving rise with successive contractions (figure 7a). In the pulsed data, the probability of detaching before the next contraction was 0.37 after the first contraction, 0.12–0.28 across contractions 2–5 and 0.43 at contraction 6 (logistic slope per contraction −0.17, *p* = 0.072); under continuous exposure it was 0.18 after the first and 0.04–0.13 thereafter (slope −0.03, *p* = 0.12). The stochastic gate produced the same flat profile (simulated slopes −0.01 to −0.13, none significant), because each visit to the contraction layer has a similar chance of reaching the detachment threshold before falling back. The memoryless choice between contracting and detaching reported previously[13] is therefore what a Markovian gate predicts, providing a simple biochemical realization of that stochastic coin toss without a dedicated branching module.

**Figure 7.**
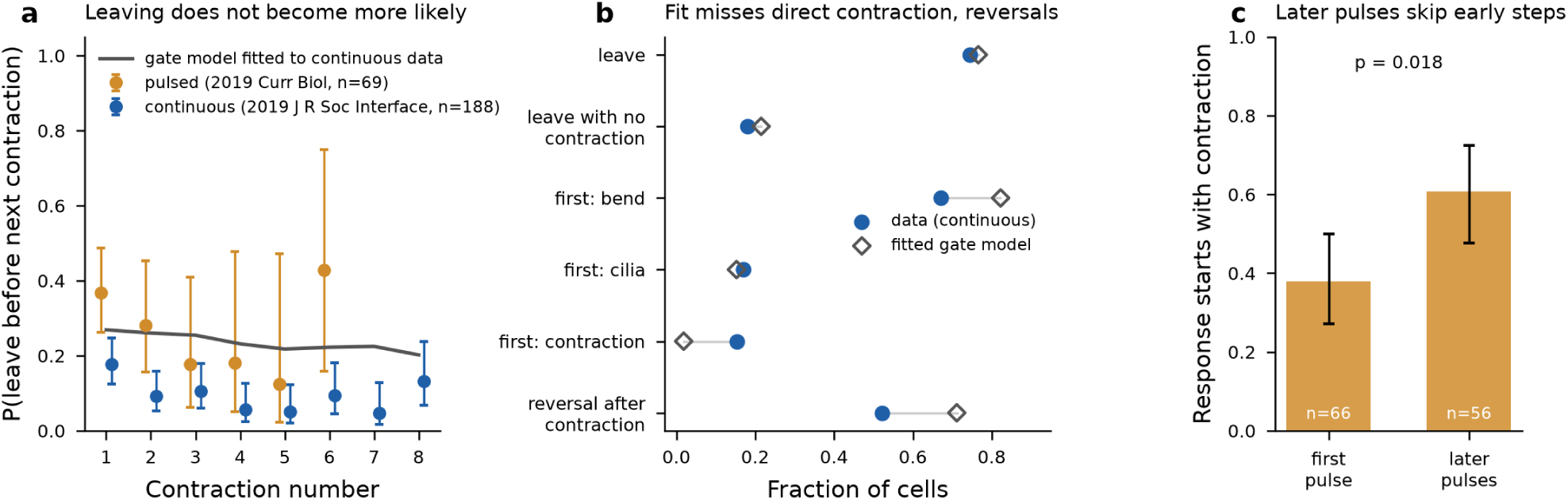
The hierarchy model tested against recorded *S. roeselii* behaviour. (a) Probability of leaving before the next contraction against contraction number for pulsed (orange; 69 cells) and continuous (blue; 188 cells) bead stimulation, with 95% Wilson intervals (points with at least four cells at risk), and for the gate model fitted to the continuous data (grey line). (b) Eight-target fit to the continuous data: observed fractions (filled circles) and fitted model (open diamonds). (c) Fraction of pulse responses that began with contraction on the first pulse and on later pulses in the pulsed data (95% Wilson intervals; Fisher’s exact test).

The two datasets differed in whether cells could leave without contracting: none of 44 detaching cells did so under pulsed stimulation[13], whereas 34 of 188 cells (18.1%) did under continuous carmine exposure[14]. The gate reconciles this difference across the two studies: distributive phosphorylation never skips the contraction layer, matching pulsed stimulation, whereas semi-processive phosphorylation skips contraction in 10%–15% of cells under sustained irritation. Fitted to eight summary statistics of the continuous data, with each simulated cell observed for the duration of its own experiment, the model (phosphorylation rate 0.0102 s^−1^, phosphatase rate 0.0513 s^−1^, processive probability 0.60, detachment at 11 sites) reproduced the fraction of cells that left (0.766 against 0.745), the fraction that left without contracting (0.215 against 0.181), the fraction whose first behaviour was ciliary reversal (0.153 against 0.170) and the median time to leave (241 against 242.5 s) (figure 7b). It failed on four counts: cells whose first behaviour was contraction (0.019 against 0.154) and the coupled fraction whose first behaviour was bending (0.823 against 0.670), reversals after contraction (0.711 against 0.521), and the median number of contractions (2 against 3) (*χ*^2^ = 79.9 over eight targets); its probability of leaving per contraction (about 0.20–0.27) was also higher than observed. Adding cell-to-cell variation in the phosphorylation rate, motivated by the uncontrolled bead dose[14], did not improve the fit (*χ*^2^ = 80.3). The 15% of cells that contract on first contact suggest a direct contraction pathway that operates in parallel with the graded gate.

The pulsed data also allow a test of history. Responses to the first pulse began with contraction, skipping bending and ciliary alteration, in 25 of 66 cases (38%), and responses to later pulses in 34 of 56 (61%; Fisher’s exact test, *p* = 0.018) (figure 7c). Within individual cells, 12 of 25 switched from a graded to a contraction-first response on later pulses and 2 switched the other way (sign test, *p* = 0.013). The latency of the first response scarcely changed (median 5 s on the first pulse and 4.5 s later). Because this shift bypasses early avoidance steps rather than altering the post-contraction detachment hazard, it is fully compatible with the memoryless contraction-versus-detachment decision[13]. A store that raises the kinase rate predicts this direction, although the fitted model predicts a much smaller change (0.025 to 0.050 of responses), and residual beads from earlier pulses[13] could also strengthen later stimuli, so this history effect is not by itself evidence for a stored memory.

### 2.7. Inheritance across cell division

Because *Stentor* maintains habituation memory in both progeny of a division[11], inheritance offers a natural test (figure 6). In an illustrative pooled store in which each daughter inherits half of every layer and replenishes its pool, savings declined with the number of divisions (0.667, 0.600, 0.467, 0.333, 0.200 and 0.067 after 0–5 divisions), identically whether divisions occurred every 1 or 3 days; in a decaying model given the same dilution, savings after one division were 0.4 or 0.2 depending on the interval (figures 6a,b). A distributed store gave both daughters savings of 0.60, whereas a store confined to the anterior half gave savings only to the anterior daughter (0.667 against 0) (figure 6c); maintenance in both progeny[11] is consistent with a distributed store. Savings depended on the inherited share through the saturating read-out rather than in proportion to it: halving the store kept 0.900 of the savings, and savings fell steeply only below a share of about 0.25. Division also restored the capacity to learn in a cell whose pool was exhausted (15 stimuli to habituate after one division; figure 6d).

**Figure 6.**
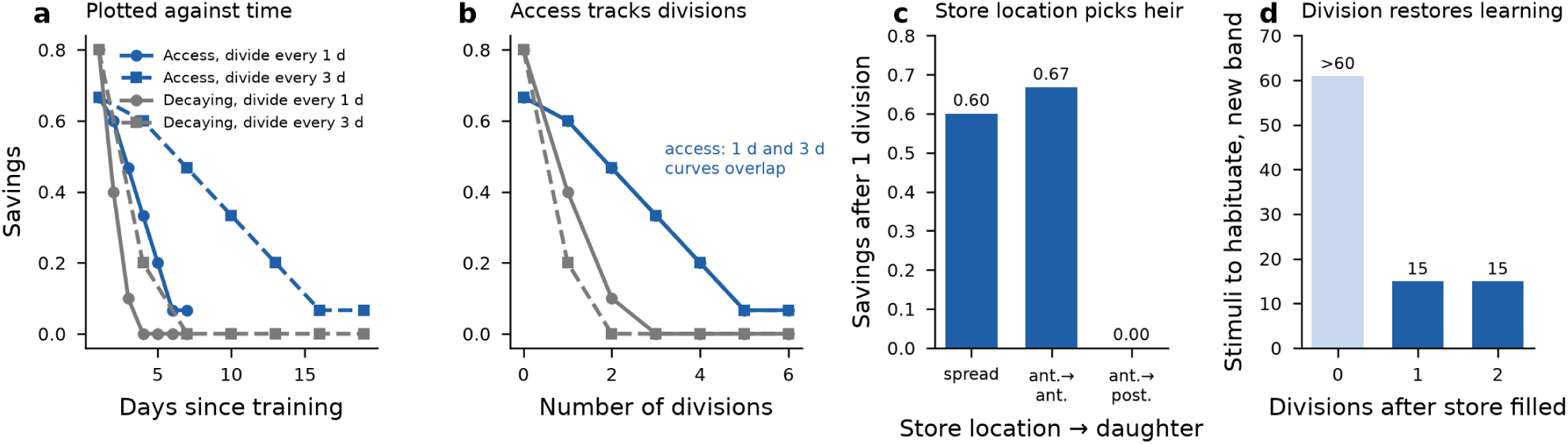
Inheritance of memory across cell division (illustrative pooled store) (a) Savings against days since training for divisions every 1 or 3 days, in the access and decaying models. (b) The same data against the number of divisions; the access-model curves for the two intervals coincide. (c) Savings after one division for a distributed store and for a store confined to the anterior half. (d) Stimuli needed to habituate to a new band after the store has filled, before and after division.

The fitted models qualify these predictions. In both fitted access models, halving the store at a division abolished the key effect (probe responses 0.71 and 0.79 after one division, close to the naive values), and both fitted architectures under-predicted the published progeny slope. The share curve of the illustrative model suggests that how strongly memory passes through division depends on how far the store sits above read-out saturation, which current data do not constrain.

## 3. Discussion

We have asked whether single-cell memory is erased at recovery or retained in a form that is inaccessible until a matching cue opens it. Three conclusions follow. First, decaying-memory models lose every memory effect at long delays, and their savings decay at the slowest rest relaxation rate; with sigmoidal read-outs, savings can outlast an apparently complete recovery, but only transiently. Second, published *Stentor* data, as reported in the literature, are fitted at least as well by decaying memory as by a permanent, gated store; both reproduce step-like switching and the reported timescales, and neither captures how sharply steps appear in real cells. Across our two earlier *S. roeselii* studies[13,14], a single multisite gate mechanistically unifies the trial-to-trial step skipping and memoryless coin-toss detachment decision observed under pulsed stimulation[13] with the direct detachments observed under continuous exposure[14], while its failure to account for immediate first-contact contractions and full pulse-to-pulse escalation points to a parallel direct-contraction pathway. Third, the architectures make opposite predictions in three regimes that have not been measured: savings measured at several delays beyond a day after full recovery, reinstatement by a weak cue that does not itself write memory, and inheritance of savings as a function of division number rather than elapsed time.

The theoretical results are modest in themselves. Theorem 1 and Proposition 3 formalize what decaying memory and its alternative mean; their value lies in turning a verbal distinction into checkable properties of specific models. Theorem 2 is the more useful result in practice, because it identifies the observable that separates the classes: the slope of log savings against delay, measured in units of 1 / *μ*_1_ rather than recovery time.

The access model has close relatives. In the language of fading memory[21,33], the store is a component whose influence does not fade, which places savings after complete recovery outside fading-memory input–output behaviour. In the language of key–value memory[29], the store holds values and the band-specific gate implements keys. Some validated parameter sets of the Eckert et al. models already contain stores, but ungated ones that the probe detects; gating such a direction would convert those networks into access models.

Several molecular mechanisms could provide a store. Self-sustaining CaMKII autophosphorylation was proposed as memory insensitive to protein turnover[34,35], and KN-93 impairs habituation in *Stentor*[11]. Multisite phosphorylation can be multistable and sharply thresholded[36–38], and kinase families expanded in the *Stentor* lineage[39,40]. Prion-like self-templating states are append-only by construction[41], and synthetic gene networks can count past events[42]. A calcium-dependent state could serve as the gate[11], and the frequency sensitivity of CaMKII[43] or stimulus-specific input channels[4] could provide keys. Protein synthesis inhibitors accelerate habituation and prolong retention in *Stentor*[11]; one interpretation within the access model is that newly synthesized, unmodified molecules close the gate by masking stored modifications, whereas in the decaying receptor-inactivation model[12], blocking translation slows receptor resynthesis (driving the rest rate toward zero) and thereby prolongs retention without a permanent store. More broadly, because cellular proteins and covalent marks turn over continuously, strictly zero rest decay does not arise passively: physically, a store requires an active bistable or self-templating switch whose autonomous escape time far exceeds experimental or inter-division intervals[34,35,41], whereas a passive slow modification still obeys Theorem 2 at its turnover rate and, without a gate, neither stays silent to a single probe after recovery nor responds selectively to a weak key. These molecular mappings remain hypotheses.

The access view must also meet the evidence that animal memories are rewritten, through reconsolidation[44] and reconstruction[45,46]. In the access model, retrieval can add layers but cannot edit them, so apparent rewriting would be the addition of a layer; this account would be refuted if the original record could be shown to be lost after reconsolidation is blocked. An extension to associative learning reproduces renewal and reinstatement after extinction but requires additional assumptions and fails to reproduce rapid reacquisition (figure S1; electronic supplementary material, Document S1).

The same distinction applies beyond ciliates. Adaptive transport in the slime mould *Physarum polycephalum* is commonly modelled by tube conductances that are reinforced by flow and decay otherwise, and Solé and Pla-Mauri recently showed that the steady states of this model are extrema of a least-action functional balancing metabolic dissipation against transport efficiency[47]. When flow ceases, conductances in this model decay exponentially[47], so it belongs to the decaying-memory class: by Theorem 2, any savings when a previously solved transport problem is presented again should decay at the conductance decay rate. A variational account explains which network an organism settles into under given boundary conditions; the question posed here is what, if anything, persists once those conditions are removed. A store read through a gate would be a degree of freedom outside the dissipation functional, and re-presenting a previously solved source–sink configuration after different rest intervals would test for one.

### 3.1. Limitations of the study

The fits use summary statistics reported in the literature, not raw single-cell records, with assigned uncertainties and almost as many parameters as independent targets; they should be repeated on raw data, which are available from the original authors on request. Drug, calcium and RNA-interference results were tabulated but not modelled. The hierarchy model was fitted only to summary statistics of one *S. roeselii* dataset, misses several of them, and was compared with the second dataset qualitatively because its pulsed protocol differs from the continuous exposure simulated; bead dose was not controlled in either dataset, and the history effect in the pulsed data is confounded with possible accumulation of beads. The division simulations use illustrative parameters. The theoretical results assume a simple, real slowest eigenvalue and, for part (c) of Theorem 2, a generic non-cancellation condition verified numerically rather than proved in general. No molecule has been identified as a store or a gate.

### 3.2. Predictions

1. After full recovery, savings measured at several delays beyond 1 day should decay exponentially if memory decays and should plateau if it is stored.
2. A weak stimulus in the trained band, below the threshold that itself causes habituation, should reinstate the habituated response with delay-invariant strength at long delays after full recovery if memory is stored and gated, whereas any effect in a decaying model must vanish at the rest relaxation rate. A control stimulus in an orthogonal sensory modality or channel[4] should have no effect in either case.
3. Savings in progeny should depend on the number of divisions since training, not on elapsed time, and on the inherited share of the store through a saturating function.
4. In *S. roeselii*, prior exposure should shorten the time to detachment and reduce order reversals; skips that persist when behaviour is scored at high temporal resolution would indicate processive access. Existing recordings show that later pulses more often evoke contraction directly; repeating this with bead removal between pulses would separate memory from stimulus accumulation.
5. KN-93 given only during training and given only during a key should have different effects if CaMKII acts in the store or in the gate.

## 4. Methods

### 4.1. Deterministic access and decaying models

Simulations were event-driven, with exact exponential relaxation between stimuli; time was in minutes. In the single-store access model, *S_b_* ← *S_b_* + *wu*(1 − *S_b_*) for *u* ≥ *u_w_* and *dS_b_* / *dt* = 0 between stimuli; *G_b_* ← *G_b_* + *c* (1 − *G_b_*) on every stimulus in band *b* and *dG_b_* / *dt* = − *G_b_* / *τ_g_* at rest; *E_b_* = *αG_b_S_b_* and *P*(contract) = 1 / (1 + (*E_b_* / *K*) ^ℎ^ ). Illustrative values were *w* = 0.05, *c* = 0.15, *τ_g_* = 12 min, *u_w_* = 0.5, *α* = 1.2, *K* = 0.35 and ℎ = 4. In the pooled form, each suprathreshold stimulus moved *w* = 2 × 10^−4^ from a free pool into the current episode’s layer, tagged with its band, and the read-out was *E_b_* = *αG_b_x_b_* / (*x_b_* + *s*_1 / 2_ ) with *x_b_* the summed layers of band *b* and *s*_1 / 2_ = 0.003. In the two-timescale decaying model, *m*_1_ ← *m*_1_ + *a*_1_*u*(1 − *m*_1_ ) and *m*_2_ ← *m*_2_ + *a*_2_*m*_1_ (1 − *m*_2_ ) on each stimulus, both relaxing at rest with time constants *τ*_1_ and *τ*_2_, and *E* = *w*_1_*m*_1_ + *w*_2_*m*_2_ with the same read-out (*a*_1_ = 0.12, *a*_2_ = 0.04, *τ*_1_ = 10 min, *τ*_2_ = 1 day, *w*_1_ = *w*_2_ = 0.6). Key tests in figures 1d and 4b,c applied three weak pulses (*u* = 0.2, interval 0.5 min) followed 0.5 min later by a unit probe. For the parameter sweeps, 6,000 sets per model were drawn log-uniformly (*a*_1_ in [0.02, 0.5], *a*_2_ in [0.005, 0.5], τ_1_ in [1, 120] min, τ_2_ in [60, 10^6^] min, *w*_1_ and *w*_2_ in [0.1, 3] for the decaying model; *w* in [0.01, 0.3], *c* in [0.02, 0.6], τ*_g_* in [1, 120] min for the access model) and retained if the probability of contraction at the end of training was below 0.2 and at least three stimuli were needed to reach criterion. In figures 1, 4d and 6, savings were 1 − *n*_re_ / *n*_0_, where *n*_0_ and *n*_re_ are the numbers of stimuli needed to reach *P* ( contract ) < 0.5 on first training and on retraining.

### 4.2. Published models of Eckert et al

We implemented the concatenated incoherent-feedforward and negative-feedback models with the published equations and parameter sets[17]. Pulses lasted 1.11 time units, with period 15 and amplitude 10 (feedforward) or period 10 and amplitude 15 (feedback). Equations were integrated with LSODA during pulses and Radau at rest. *μ*_1_ was obtained from the numerically computed Jacobian at the resting state.

In figures 2 and 4a,b, savings were one minus the ratio of the excess response summed over the first 10 retraining stimuli to the same sum in the naive session, and complete recovery meant a probe within 5% (or 2%, where stated) of its naive value. The key test applied three pulses at 10% or 2% of the training amplitude followed by a probe and compared the result with a naive cell given the same key. For figure 4a, the recovery time was the first rest, on a logarithmic grid, after which a probe reached at least 95% of the first naive response. For figure 2, we used the published log_10_ sensitivity range of each parameter, evaluated the published sets, one-at-a-time extremes just inside each edge and 200 joint log-uniform samples per model, and retained sets whose final response was below half their peak response (295 sets). Each was trained with 200 stimuli and tested after rests of 1, 3, 10 and 30 times 1 / *μ*_1_.

### 4.3. Stochastic single-cell models

Each cell occupied a responsive (R) or habituated (H) state, switching in continuous time with hazards *k_f_* = *k_f_*_, max_*x*^ℎ^ / (1 + *x*^ℎ^ ) for R→H and *k_b_* = *k_b_*_, max_ / (1 + *x*^ℎ^ ) for H→R, where *x* = *E* ( *t*) / *K* ( *u*) and *K*(*u*) = *K*_0_*u^γ^* depends on stimulus force *u*. On each stimulus a cell contracted with probability *P*_1_ in R or *P*_2,_ *_i_* in H, with *P*_2,_ *_i_* drawn per cell from a Beta distribution with mean *P*_2_ and coefficient of variation 0.7, fixed from the reported heterogeneity[5]. The variants differed only in the drive *E* ( *t*) . In the single-gate access model, the store was written on each suprathreshold stimulus as *S* ← 1 − (1 − *S*)exp( − *uw*) (keeping *S* in [0, 1] at all forces) and never decayed, a gate opened on every stimulus and closed with time constant *τ_g_*, and *E* = *GS*. In the two-timescale access model, the gate had two layers (*g*_1_ ← *g*_1_ + *c*(1 − *g*_1_ ), *g*_2_ ← *g*_2_ + *cg*_1_ (1 − *g*_2_ )) closing with *τ_g_*_1_ and *τ_g_*_2_, and *E* = (*g*_1_ + *g*_2_ )*S*. In the decaying model, *m*_1_ ← 1 − (1 − *m*_1_ )exp( − *ua*_1_ ) and *m*_2_ ← 1 − (1 − *m*_2_ )exp( − *ua*_2_*m*_1_ ) relaxed to baseline, and *E* = *m*_1_ + *m*_2_. Eight parameters were shared. The 5.3-mm force was set to 1.325 times the 4.0-mm force, assuming force proportional to swing, and the force-sensitivity target (T09) was evaluated on the forward switching ratio between 4.0 and 5.3 mm. Population expectations were computed exactly from the master equation of the two-state chain; step-time statistics used the exact distribution of the first stimulus at which a cell is in H. Single-cell rasters, step detection (the Fisher-exact procedure of Rajan et al. [5], *P* < 0.02) and progeny regressions used stochastic simulation with the same hazards.

### 4.4. Hierarchy model

Gate depth *A* on a 12-site protein was simulated with the Gillespie algorithm (time in seconds). Phosphorylation occurred at rate *k_p_* (1 + *βS*) (12 − *A*) with *k_p_* = 0.03 s^−1^ and dephosphorylation at rate *k_d_A* with *k_d_* = 0.005 s^−1^. In semi-processive cells, each phosphorylation event added a further geometric(0.5) number of sites with probability 0.3. Behaviour was bending at *A* ≥ 2, ciliary reversal at *A* ≥ 5, contraction at *A* ≥ 8 and detachment (absorbing) at *A* ≥ 11; trials lasted up to 600 s. The store was written after each exposure as *S* ← 1 − (1 − *S*)exp( − *w_s_T*_supra_), with *T*_supra_ the time spent at *A* ≥ 8, *w_s_* = 0.05 s^−1^ and *β* = 1. Experienced cells received one or three prior exposures, each followed by 1 h of rest. Sequences were scored with a 2-s minimum dwell and without a filter. The deterministic ladder used the mean-field equation 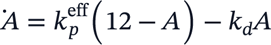 with lognormal cell-to-cell variation in *k_p_* (*σ* = 0 or 0.5).

### 4.5. Behavioural data from *S. roeselii*

Pulsed data were parsed from the time-stamped sequences in the supplemental spreadsheet of Dexter et al.[13] (symbols R, rest; P, pulse; A, ciliary alteration; B, bending; C, contraction; D, detachment); each spreadsheet cell in columns D–M recorded one organism, including the four long sequences stored at the bottom of the sheet (“see below”). Three cells annotated as detaching and reanchoring were followed up to their first detachment, and Experiment 18B (20 contractions after a single pulse) was excluded as an outlier as in the original study, yielding all 69 organisms across 56 videos, 44 of which detached, and 122 pulses followed by at least one behaviour. Continuous-exposure data were taken from Table 1 of Trinh et al.[14] (B, bending; R, ciliary reversal; C, contraction; L, leave), using the recorded number of contractions rather than the compressed sequence string, and each organism’s observation window was set to the duration of its experiment. The probability of leaving after the *k*th contraction was estimated as the number of organisms that left after exactly *k* contractions divided by the number with at least *k*, treating organisms that did not leave as censored at their last contraction; trends were tested by logistic regression on person-period data (restricting to uncensored contractions with a known next event likewise showed no upward trend: pulsed slope −0.20, p = 0.048; continuous slope −0.03, p = 0.17). The hierarchy model was fitted to eight summary statistics of the continuous data (fractions leaving, leaving without contraction, first behaviour bending, ciliary reversal or contraction, and reversal after contraction, with binomial standard errors; median number of contractions and median time to leave, with assigned standard errors of 0.5 and 25 s) by grid search followed by Nelder–Mead minimization of *χ*^2^, using common random numbers, a 2-s scoring filter and 12 sites (because the three first-behaviour fractions sum to 187/188, χ² serves as a composite weighted-least-squares discrepancy index rather than an eight-degree-of-freedom Pearson test). In the simulations, a contraction was counted at each entry into the contraction layer.

### 4.6. Division

At division, every layer of the pooled store was multiplied by the inherited share (0.5 for a distributed store; 1 or 0 for a store confined to one half, depending on the daughter), and the free pool was refilled. The same dilution was applied to the memory variables of the decaying model (*τ*_2_ = 3 days). For the share curve, cells were trained for one session (60 stimuli at 1-min intervals), rested for 1 day, divided with shares from 0 to 1, and retrained after a further day.

### 4.7. Statistical analysis

Fits minimized *χ*^2^ = ∑( (model − target ) / *σ*) ^2^ over 14 targets (11 point targets and 3 one-sided targets entered as hinge penalties). Because none of the source articles reports uncertainties for these values, *σ* was assigned per target (Table S2). Optimization used differential evolution (population 20, up to 400 generations) followed by 13-start Nelder–Mead refinement. AIC = *χ*^2^ + 2*k* and BIC = *χ*^2^ + *k*ln*n* with *n* = 14; these are relative indices only, and AICc is undefined because *n* is close to *k*. Fractions in Table 1 are given with 95% Wilson intervals (n = 3,000 trials per condition), and each condition was repeated with five random-number streams. Gamma distributions were fitted to detachment times by maximum likelihood with location fixed at zero.

### 4.8. Data sources and software

Quantitative results for *S. coeruleus* were extracted from published articles [5,11,12] and are listed with verbatim source quotations in electronic supplementary material, Table S1. *S. roeselii* behaviour under pulsed bead stimulation (time-stamped sequences, 69 cells) was taken from the supplemental spreadsheet of Dexter et al. [13], and behaviour under continuous carmine-bead exposure (188 cells) from Table 1 of Trinh et al. [14] (videos at Mendeley Data, linked in its Table S1). The published habituation network models and their sensitivity ranges are those of Eckert et al. [17] (https://github.com/vms10/cell_habituation). Analyses used Python 3.11.15 with NumPy 2.4.6, SciPy 1.17.1, pandas 2.3.3, statsmodels 0.14.6 and Matplotlib 3.11.0.

## Ethics

This work did not require ethical approval. It reanalyses published behavioural records of free-living ciliates and involves no new experiments.

## Data accessibility

All data analysed are published: the *S. roeselii* behavioural records of Dexter et al. [13] and Trinh et al. [14], and quantitative results from published *S. coeruleus* studies, compiled with source quotations in electronic supplementary material, Table S1. Code to reproduce every simulation, fit and figure, together with the derived data tables, is available at https://github.com/PrabakaranLab/forgetting-without-erasure-stentor. An archived release will be deposited with a DOI on acceptance.

## Declaration of AI use

AI-assisted tools (Anthropic Claude and Google Gemini) were used during the preparation of this work to assist with writing simulation and data-analysis scripts, checking mathematical derivations and numerical reproducibility, and drafting and editing manuscript text. The author reviewed, verified and takes full responsibility for all code, analyses, mathematical proofs and manuscript content.

## Authors’ contributions

S.P.: conceptualization, methodology, formal analysis, software, writing—original draft, writing—review and editing.

## Acknowledgements

The author thanks the authors of the primary experimental and modelling studies reanalysed here for making their behavioural spreadsheets and model code publicly available.

## Electronic supplementary material

Document S1. Formal statements and proofs (Theorems 1 and 2, Proposition 3), the check across validated parameter ranges at all delays, and the extinction extension with figure S1.

Table S1. Quantitative results extracted from published articles, with source quotations, and their use in fitting.

Table S2. Fitted parameters, per-target residuals and model-comparison statistics.

