## Supplementary File for "Forgetting without erasure? Theory and tests for permanent, gated memory in single cells"

### Electronic supplementary material


#### Document S1

*Journal of the Royal Society Interface*

#### S1. Decaying-memory models: formal statements and proofs

Every numerical value in this document is generated by code/corrections_code.py in the accompanying repository (https://github.com/PrabakaranLab/forgetting-without-erasure-stentor).

##### S1.1 Setting

- **State and dynamics.** A cell has state $x(t) \in X \subset \mathrm{R}^n$, with $X$ compact and forward-invariant. It evolves as $\dot{x} = F(x, u)$, with input $u \geq 0$ and $F \in C^2$. *Rest* means $u \equiv 0$, and $\varphi_\tau$ denotes the rest flow.
- **Naive, trained and rested states.** The naive cell is at $x_0$. Training ends at $x_h$. After a rest of length $\tau$ the state is $\xi_\tau = \varphi_\tau(x_h)$.
- **Tests.** A test $v$ is a finite input sequence applied from a state $\xi$. Its test functional is $\Phi_v(\xi)$. Three tests are used:
  - the single probe, $v = p$;
  - $N$ retraining stimuli, $v = r$, with $\Phi_r(\xi) = \sum_{j=1}^{N} \Phi_p(\Pi_j \xi)$, where $\Pi_j$ is the composed pulse-and-rest map up to just before pulse $j$ (so $\Pi_1 = \mathrm{id}$);
  - a weak key followed by a probe, $v = k$.
- **Regularity.** Solutions depend continuously on initial conditions, and $C^1$ for $C^2$ fields. So every $\Phi_v$ is continuous, and it is $C^1$ wherever the read-out is $C^1$.
- **Memory measures.**
  - recovery deficit: $D(\tau) = \Phi_p(x_0) - \Phi_p(\xi_\tau)$;
  - savings: $S(\tau) \propto \Phi_r(x_0) - \Phi_r(\xi_\tau)$;
  - key effect: $K(\tau) \propto \Phi_k(x_0) - \Phi_k(\xi_\tau)$.
- **Two savings measures.** Theorem 2 concerns the smooth, summed-response measure of savings. The stimuli-to-criterion measure is integer-valued. It is a step function of such sums and inherits their asymptotics only up to quantization.

**Definition (decaying memory).** Every rest trajectory converges to a closed set $E_0$ of rest equilibria, and $\Phi_v(e) = \Phi_v(x_0)$ for all $e \in E_0$ and all tests $v$. This covers two cases: - a unique globally attracting rest state; - neutral directions that rest returns to baseline, such as $R_1, R_2$ in Eckert *et al.*'s published parameter sets (Remark S1.7).

#### S1.2 Theorem 1 (formalization): decaying memory forgets everything observable

If a model has decaying memory, then $\Phi_v(\varphi_\tau(x_h)) \to \Phi_v(x_0)$ for every finite test $v$ and every training history. In particular $D, S, K \to 0$.

*Proof.* Compactness gives $\text{dist}(\xi_\tau, E_0) \to 0$. Choose $e_\tau \in E_0$ nearest to $\xi_\tau$. Because $\Phi_v$ is uniformly continuous on $X$, $|\Phi_v(\xi_\tau) - \Phi_v(e_\tau)| \to 0$, and $\Phi_v(e_\tau) = \Phi_v(x_0)$. □

**Status.** This is the definition plus continuity, and we claim no depth for it. Its role is to fix the model class precisely, so that the comparison is between classes rather than between two particular models. The substantive work lies in showing that specific published models belong to the class. For Eckert *et al.*’s models, this means checking that rest returns the zero-eigenvalue response variables $R_1, R_2$ to baseline. Some validated parameter sets fail this check (Remark S1.7).

#### S1.3 Theorem 2: rates of decay of memory effects

**Assumptions (H).** - Near the limit point $e_\infty = \lim_\tau \xi_\tau$, the set $E_0$ is a $C^2$ normally hyperbolic attracting manifold of equilibria. - The transverse rest spectrum satisfies $-\mu_1 > -\text{Re}\mu_2 \geq \ldots$. The slowest rate $\mu_1 > 0$ is real and simple, with right eigenvector $w_1$. - The post-training state has a nonzero coefficient $c_1$ along $w_1$.

Variation of constants along the $C^2$ stable fibres (Fenichel, 1971) then gives

$$\xi_\tau - e_\infty = c_1 \, w_1 \, e^{-\mu_1 \tau} + o(e^{-\mu_1 \tau}). \qquad (*)$$

**Theorem 2(a): non-degenerate tests.** Suppose $\Phi_v$ is $C^1$ near $e_\infty$ and

$$a_v := \nabla \Phi_v(e_\infty) \cdot w_1 \neq 0 \qquad \text{(non-degeneracy)}.$$

Then $\Phi_v(\xi_\tau) - \Phi_v(x_0) = c_1 a_v \, e^{-\mu_1 \tau}(1 + o(1))$. The effect measured by $v$ decays at exactly $\mu_1$.

**Theorem 2(b): rate floor.** For every $C^1$ test, $|\Phi_v(\xi_\tau) - \Phi_v(x_0)| = O(e^{-\mu_1 \tau})$. If $a_v = 0$, the effect decays strictly faster than $\mu_1$. No memory effect of a decaying model outlives its slowest rest mode.

**Theorem 2(c): flat read-out, so the probe is degenerate.** Suppose the probe acts through an expressed-memory variable, $\Phi_p = g \circ \ell$, where: - $\ell \in C^1$, $\ell \geq 0$, and $\ell = 0$ on $E_0$; - $b := \nabla \ell(e_\infty) \cdot w_1 \neq 0$, with $c_1 b > 0$; - $g(E) = g(0) - \kappa E^h(1 + o(1))$ as $E \to 0^+$, with $h > 1$ and $\kappa > 0$. The Hill read-out $g(E) = 1 / (1 + (E/K)^h)$ has this form with $\kappa = K^{-h}$.

Then $a_p = g'(0) \, b = 0$, and

$$D(\tau) = \kappa \, (c_1 b)^h \, e^{-h\mu_1 \tau} \, (1 + o(1)),$$

so the probe deficit decays at $h\mu_1$.

The retraining test is different:

$$a_r = \sum_{j=2}^{N} g'(E_j) \, \nabla \ell(\Pi_j x_0) \cdot D\Pi_j(x_0) \, w_1, \qquad E_j = \ell(\Pi_j x_0).$$

- The $j = 1$ term vanishes because $g'(0) = 0$. - Later terms are evaluated at states with $E_j > 0$, where $g'(E_j) \neq 0$. So $a_r \neq 0$ outside a non-generic cancellation set. - Then $S(\tau) \propto c_1 a_r e^{-\mu_1 \tau}(1 + o(1))$, which decays at $\mu_1$. - The key effect also decays at $\mu_1$. Its coefficient carries the factor $g'(E_k) \approx -h\kappa E_k^{h-1}$ at the small post-key level $E_k > 0$, so the key effect starts small.

*Proof.* - (a) Taylor-expand $\Phi_v$ at $e_\infty$, substitute $(*)$, and use $\Phi_v(e_\infty) = \Phi_v(x_0)$. - (b) The bound follows from $(*)$ and the mean-value theorem. If $a_v = 0$, the remaining terms are $O(e^{-2\mu_1\tau})$ (up to a factor τ if μ2 = 2μ1) or come from faster modes, $O(e^{-\mathrm{Re}\mu_2\tau})$. - (c) By (a) applied to $\ell$, $\ell(\xi_\tau) = c_1 b\, e^{-\mu_1\tau}(1 + o(1)) \to 0^+$. Substituting into $g$ gives $D$. The expression for $a_r$ is the chain rule applied to $\sum_j g \circ \ell \circ \Pi_j$. □

**Order of the degeneracy.** For a Hill read-out with linear $E$, the order is $h$. More generally: - If $g$ is flat to order $q$ and $E$ is linear in the slow mode, the deficit decays at $q\mu_1$. - If a faster mode $j$ also enters the probe at first order, the deficit decays at $\min(q\mu_1, \mathrm{Re}\mu_j)$.

The rate is always greater than $\mu_1$.

#### Numerical check of Theorem 2(c)

**Model.** The two-timescale decaying model of the main text (DecayModel in models.py), with $\tau_1 = 10$ min, $\tau_2 = 1$ day and hence $\mu_1 = 1/\tau_2$. The read-out was a Hill function with $K = 0.35$.

**Protocol.** 60 pulses at 1-min intervals, a rest of $\tau$, then 10 retraining pulses.

**Measures.** - Deficit: $x/(1+x)$ with $x = (E/K)^h$, a form that avoids cancellation. - Savings: the mean per-pulse reduction in $P(\mathrm{contract})$ over the 10 retraining pulses, relative to a naive cell. - Decay rates: fitted log-slopes over $4\tau_2$–$12\tau_2$.

| Read-out | Deficit decay rate | Savings decay rate | Ratio | Predicted ratio |
| --- | --- | --- | --- | --- |
| Hill $h = 1$ (non-degenerate, $g'(0) \neq 0$) | 0.9983 $\mu_1$ | 0.9988 $\mu_1$ | 0.9995 | 1 |
| Hill $h = 2$ | 2.0000 $\mu_1$ | 1.0005 $\mu_1$ | 1.9990 | 2 |
| Hill $h = 4$ (the paper’s read-out) | 4.0000 $\mu_1$ | 1.0010 $\mu_1$ | 3.9960 | 4 |

- **Fitting window.** For $h = 4$, the ratio was 3.9998 over $8\tau_2$–$12\tau_2$ and 3.9593 over $2\tau_2$–$8\tau_2$. The early window is lower because the savings slope there (1.0103 $\mu_1$) has not yet reached its asymptote.
- **Finite delays in the same model.** Savings measured as stimuli to criterion, with the probe deviation from naive in parentheses:
  - 1 day: savings 0.5 (deviation 0.0421);
  - 2 days: savings 0.2 (deviation 8.0e-04);
  - 3 days: savings 0.1 (deviation 1.5e-05);
  - 5 days: savings 0.0 (deviation 4.9e-09).

#### Corollaries

1. **Rate hierarchy.**
   - Every memory effect of a decaying model decays at $\mu_1$ or faster.
   - Effects measured with non-degenerate tests decay at exactly $\mu_1$. Savings and key effects are generically non-degenerate, because the test itself moves the cell to states where the read-out has non-zero slope.
   - The single-probe deficit is degenerate whenever the read-out is flat at the naive state. For a Hill read-out it decays at $h\mu_1$.

   - “One rate for all tests” therefore holds only for read-outs with non-zero slope at the naive state. This includes the published Eckert *et al.* models, whose measured savings decay rates were 0.9932 (feedforward) and 0.9996 (feedback) times $\mu_1$.

2. **Ratio of savings to deficit.**
   - In the non-degenerate case, $S / D \to a_r / a_p$, which is finite.
   - For a flat read-out of order $h$, $S / D \sim C e^{(h-1)\mu_1\tau} \to \infty$.
   - Savings that outlast the probe deficit are therefore generic for sigmoidal read-outs. They do not need a specially tuned “silent” slow mode. $S$ itself still decays to zero at $\mu_1$.

3. **Finite-delay window.**
   - Write $S \approx Ae^{-\mu_1\tau}$ and $D \approx Be^{-h\mu_1\tau}$. “Complete recovery” ($D < \varepsilon$) then coexists with “savings” ($S > \delta$) for

   $$\frac{1}{h\mu_1}\ln\frac{B}{\varepsilon} < \tau < \frac{1}{\mu_1}\ln\frac{A}{\delta}.$$

   - This window is non-empty whenever $\varepsilon > B(\delta / A)^h$. A decaying model can therefore pass any single-delay test of “savings after complete recovery”.
   - The test that separates the two classes is the **time course of savings**. In a decaying model, $\frac{d}{d\tau}\ln S \to -\mu_1 < 0$. In the access model, $S \to S_\infty > 0$: a plateau, approached at the gate rate $1 / \tau_g$.

4. **Persistence needs slow relaxation.** Savings above $\delta$ at delay $T$ require $\mu_1 \leq \ln(A / \delta) / T$.

##### S1.4 Check across Eckert *et al.*’s validated parameter ranges at all four delays

**Parameter sets.** 295 habituating sets: the published sets, one-at-a-time extremes and joint samples. Each was trained with 200 stimuli and then rested for $k / \mu_1$.

| Rest | Probe within 5% | … and savings > 0.05 | Max savings | … and \|key\| > 0.05 | Probe within 2% | … and savings > 0.05 | Max savings |
|---|---|---|---|---|---|---|---|
| $1 / \mu_1$ | 17 | **15** / 295 | 0.281 | 4 (max 0.109) | 9 | 9 | 0.281 |
| $3 / \mu_1$ | 29 | **8** / 295 | 0.202 | 8 (max 0.097) | 18 | 2 | 0.159 |
| $10 / \mu_1$ | 275 | **0** / 295 | – | 0 | 270 | 0 | – |
| $30 / \mu_1$ | 275 | **0** / 295 | – | 0 | 270 | 0 | – |

**Which sets qualify.** All qualifying sets are from the feedforward model: - at $1 / \mu_1$: 11 jointly sampled, 4 one-at-a-time extremes; - at $3 / \mu_1$: 8 one-at-a-time extremes.

**Savings in these sets decay as Corollary 3 predicts.** - In the 15 sets that qualify at $1 / \mu_1$, savings fell from $1 / \mu_1$ to $3 / \mu_1$ by a median factor of 0.151 (range 0.072–0.183). The prediction is $e^{-2} = 0.135$. - In the 8 sets that qualify at $3 / \mu_1$, savings fell from $3 / \mu_1$ to $10 / \mu_1$ by a median factor of 0.00114 (range 0.00103–0.00114). The prediction is $e^{-7} = 0.00091$.

**What the zero counts mean.** At $10 / \mu_1$ and $30 / \mu_1$ every effect is scaled by about $e^{-10}$ or $e^{-30}$, so Theorem 1 guarantees the zero counts. They are reported for completeness and are not evidence in themselves.

**Comparison with the access model.** The difference between the two classes is asymptotic, not present at every delay. Under the same summed-response definition of savings, the access models gave 0.625 (single store) and 0.553 (pooled) at 1, 7, 30 and 365 days alike.

#### S1.5 Proposition 3 (formalization): what complete recovery with non-decaying savings requires

Suppose a model shows $D(\tau) \to 0$ together with $\liminf |S(\tau)| > 0$ or $\liminf |K(\tau)| > 0$. Then: - (i) **A store exists.** The model does not have decaying memory, so some rest limit state $e$ has $\Phi_r(e) \neq \Phi_r(x_0)$ or $\Phi_k(e) \neq \Phi_k(x_0)$. We call such a state a *store*. - (ii) **The store is invisible to one probe:** $\Phi_p(e) = \Phi_p(x_0)$. - (iii) **Stimulation reveals it.** Since $\Phi_r = \sum_j \Phi_p \circ \Pi_j$ and the $j = 1$ terms agree, some later $\Pi_j e$ gives a different probe response from $\Pi_j x_0$. Stimulation within the test therefore converts the invisible difference into a response difference. We call this a *gate*.

*Proof.* Part (i) is the contrapositive of Theorem 1. Part (ii) follows from $D \to 0$ and continuity. Part (iii) is the decomposition of $\Phi_r$. □

**Status.** - Parts (i)–(ii) restate Theorem 1. - Part (iii) names a mechanism; it does not derive one. “Gate” is an operational word for “the effect appears only after the test has moved the state”. - Separating storage from access is therefore sufficient, not shown to be necessary. Within this framework, complete recovery with permanent savings requires a non-decaying variable that is silent to a single probe and becomes readable only through the test’s own stimulation. The access model $E = \alpha G S$ is the minimal bilinear realization of that requirement, not the only possible one.

#### S1.6 What is non-trivial

1. **Theorem 2(b), the rate floor.** This is a quantitative, falsifiable statement about the whole class: no memory effect outlives $1 / \mu_1$, and $\mu_1$ is computable from the model’s rest Jacobian. It was confirmed on the published models, with ratios 0.9932 and 0.9996.
2. **Theorem 2(c), the flat read-out.** It gives a generic, untuned mechanism by which decaying models show savings after near-complete recovery. Corollary 3 gives the explicit window in which this happens. This mechanism accounts for the decaying-model sets in the main text (figure 1) that pass a 7-day test, and for the 15/295 and 8/295 Eckert sets in S1.4.
3. **The discriminating observable.** The slope of $\ln S$ against delay is $-\mu_1$ for decaying memory and 0 for a store. A handful of delays suffices to estimate it, whereas the presence of savings at any single delay cannot discriminate the two classes.
4. **Membership checks.** The published models belong to the class only if the neutral $R_1, R_2$ response variables return to baseline during rest. Some validated parameter sets violate this and leave a permanent residue that is not gated (S1.7).

#### S1.7 Remarks

- **Neutral directions in Eckert *et al.*’s models.**
  - During initial rest while $M_1, M_2 > 0$, enzymatic inactivation damps $R_i$ by approximately $\exp(-k_{\mathrm{Ri,i}} M_i(t_h)/(K_i k_{\mathrm{Mi,i}}))$: $\exp(-9509)$ and $\exp(-780)$ in the published feedforward set, and $\exp(-32876)$ and $\exp(-6542)$ in the published feedback set (whose unique rest equilibrium $X = 0$ has a quadratic centre manifold along $R_1, R_2$ that is thus bypassed over all observable delays), driving $R_1$ and $R_2$ indistinguishably close to 0.

  - When the rest damping exponent for R2 is of order unity or smaller (as in 31 jointly sampled feedforward sets), rest leaves a macroscopic $R_2$ residue. This residue is a store that is not gated. The probe can detect it, as permanent facilitation, so savings after complete recovery do not arise.
  - Among the 15 sets that qualify at $1 / \mu_1$, those whose savings plateau (figure 2g) have negative savings at $30 / \mu_1$. For these sets, $| \text{ savings } |$ /probe deviation lies between 0.89 and 1.30 (n = 5).
- **Fading memory.** Theorem 1 is the dynamical-systems counterpart of the fading-memory property (Boyd & Chua, 1985).
- **Hypotheses.**
  - Theorem 1 needs only compactness and continuity.
  - Theorem 2 needs (H) and $C^1$ test functionals.
  - Part (c) additionally needs the expansion of the read-out and $b \neq 0$. Its statement about savings needs the generic condition $a_r \neq 0$, which we checked numerically for DecayModel.
  - Proposition 3 needs only Theorem 1 and the decomposition of the retraining test.

**Data.** The values in this section are in theorem2_degenerate_rates.csv, decaymodel_intermediate_delays.csv, sweep_all_delays_counts.csv and access_model_reference_savings.csv, all generated by code/corrections_code.py from data/eckert_sweep_mu1.csv and code/models.py in the accompanying repository.

#### S2. Extinction as an added layer

The access architecture extends naturally to associative learning. We let acquisition, in which a cue is paired with a reinforcer, write an excitatory layer, and extinction, in which the cue is presented alone, write a new inhibitory layer. Neither layer is ever erased. We compared this model with the Rescorla–Wagner model, in which extinction unlearns the original association (figure S1).

With no further assumptions, the architecture alone produced renewal when the cue was tested back in the acquisition context after extinction elsewhere (ABA renewal: 0.73, against 0.26 for Rescorla–Wagner). It also produced reinstatement after unsignalled reinforcement (0.59, against 0.15). Two further phenomena required an additional assumption, taken from Bouton’s account of extinction. Renewal after extinction in the acquisition context (AAB) and strong renewal in a third context (ABC) required extinction layers to be more context-specific than acquisition layers. Spontaneous recovery additionally required the accessibility of extinction layers to fade with time. With these assumptions the model gave AAB renewal of 0.69, ABC renewal of 0.71, ABA renewal of 0.90, reinstatement of 0.77 and spontaneous recovery after 30 days of 0.92. The corresponding control tests gave 0.09–0.18. The model did not reproduce rapid reacquisition after extinction: reacquisition took 5 trials against 6 in original acquisition, a difference we do not regard as a reproduction of the effect.

**Methods.** Each layer carried a sign (excitatory for acquisition, inhibitory for extinction), a context tag and a time stamp. Its retrieval weight at test in context $c$ and time $t$ was $\left[ (1 - k) + k\, 1\{c = c_e\} \right] e^{-(t - t_e) / T}$. For excitatory layers $k = 0.2$ and $T = \infty$. For inhibitory layers $k = 0.9$ and $T = 10$ days in the asymmetric case, and $k = 0.5$ and $T = \infty$ for both in the symmetric case. Reinforcer exposure opened a reinforcer-keyed gate that decayed with a time constant of 2 days. In the Rescorla–Wagner comparison, learning rates were 0.3 for the cue and 0.05 for the context.

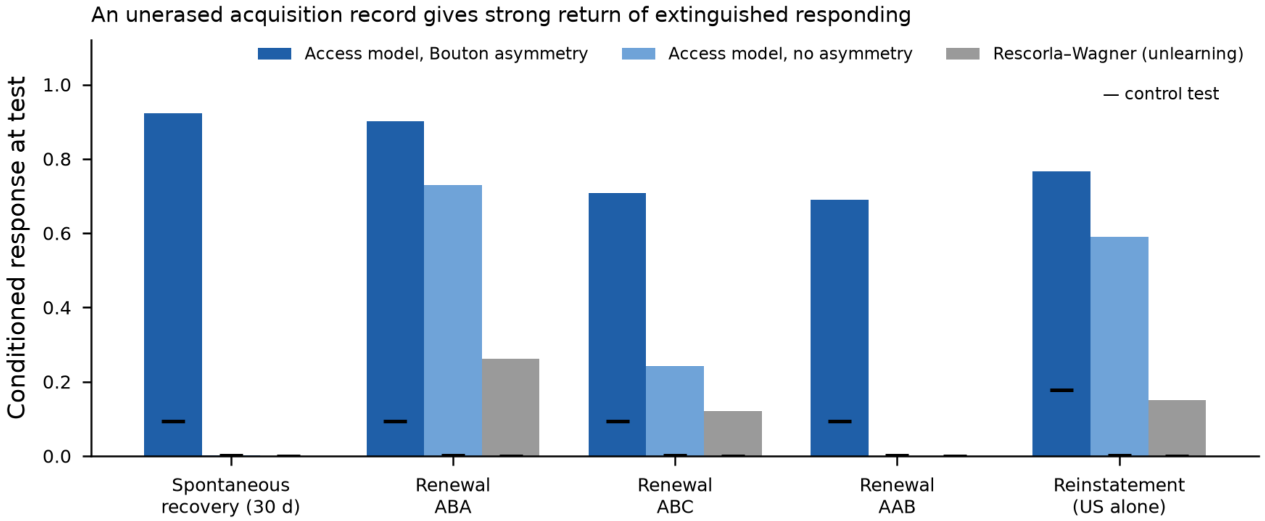


**Figure S1. Return of extinguished responding in the access model, related to the Discussion.** Responses at test (bars) and in the matching control tests (black ticks) for spontaneous recovery, renewal in three designs and reinstatement, for the access model with and without the asymmetry between acquisition and extinction layers proposed by Bouton (2004), and for the Rescorla–Wagner model.
